# Multiscale Analysis of Molecular Motor Dynamics – Probing Effects of Glucose Level and Cell Environment Changes

**DOI:** 10.64898/2026.12.03.771207

**Authors:** Christian Wimmenauer, Philipp Hagemann, Thomas Heinzel, Jürgen Horbach, Cornelia Monzel

## Abstract

Single molecule tracking (SMT) is a powerful tool to elucidate the rich dynamics of motor proteins in cells and has led to fascinating insights about the motion of kinesin motors over the last decades. A particular challenge is yet to understand the motors’ transient dynamics as well as the stationary dynamics in the heterogeneous environment of the cell that strongly confines the motion of a motor protein. While the common practice of individual trajectory (segment) analyses enables to extract kinematic parameters at discrete time points, the full microscopic information about the ensemble behaviour can be provided via the van Hove correlation function (vHcf) of the SMT data. Here, we report the experimental determination and analysis of SMT data of the motor protein kinesin Kif5c in different cells as well as in glucose - supplemented or - depleted environments covering a large spatio-temporal range. For all considered cells, we find the vHcf and its second moment, the mean-squared displacement (MSD), to approach a stationary behaviour in the long-time limit. Here, the vHcf probability distribution exhibits cell-specific signatures of confinement, arising from the crowded cytoplasmic environment and the cellular boundary. The analysis of individual trajectories within the local tubulin network reveals tubulin-density-dependent motion characteristics in different cell lines: lower tubulin densities give rise to larger mean squared displacements and an increasing fraction of motors moving in a directed manner. Nutrient deprivation or surplus in the same cell leads to a slight decrease in motor mobility, with largest displacements and most efficient transport occurring in case of regular culture conditions. Hence, this multiscale analysis presents the benefits of extending individual trajectory analyses by the study of vHcf probability distributions and provides comprehensive insights into the effects of the local tubulin network or the subcellular confinement on the Kif5c motor dynamics.

**SIGNIFICANCE:** The work provides a comprehensive interpretation of the displacement distribution observed for motor proteins inside living cells experiencing rich transient dynamics spanning confined random motion toward active transport along the tubulin filament network. The results support a first-principle analysis of the displacement distribution function to characterize the ensemble behaviour, e.g. via the van Hove correlation function. They further represent a deeper justification for the common practice of trajectory segmentation in order to estimate kinematic parameters, since these cannot be reliably extracted from the displacement distributions. The acute tracking and comprehensive analysis of Kif5c motion following both approaches puts earlier work in a new context and shows the importance to scan the motion over a large range of displacements and timescales.

## INTRODUCTION

Single molecule tracking (SMT) is a powerful tool to gain insights into a variety of dynamic biological processes, such as membrane protein dynamics (1, 2), molecular motor motion (3, 4), viral entry (5), clathrin-mediated endocytosis (6), small GTPase diffusion (7), efficient drug delivery (8), as well as the probing of cytoplasmic viscosity and molecular mobility (9, 10). Here, the molecule of interest is typically labeled with a fluorophore and its trace is followed by continuous recording of fluorescent images with a temporal resolution of several milliseconds. The molecular motion is detected with an algorithm, which first determines molecular positions with several 10 nm accuracy by fitting a 2D Gaussian to the diffraction limited spot and extracting its central position (11). From one image to another, individual spots are thereafter connected to derive the molecular trajectory, e.g. by minimizing a cost matrix (12) or using maximum likelihood estimators (11) to link the particle positions.

Two approaches are common to interpret SMT data. The first approach is to segment trajectories into sequences of characteristic motion, classified, for example, as directed, diffusive, confined or immobile. The segments are subsequently analyzed individually and averaged over a suitable selection to determine kinematic parameters, such as diffusion coefficient, drift speed, confinement extent etc. (13–15) While this approach provides valuable insights into the characteristics of individual trajectories, it typically involves a non-universal selection of trajectories, their ad hoc segmentation, or the restriction to particular time intervals, which capture special cases of the transient motion and hence may bias the interpretation. Within the second approach, the self-part of the van Hove correlation function (vHcf) (16), also known as the displacement distribution function, is calculated from SMT data averaged over a large number of trajectories (17–21). This concept has the advantage of universal validity, as it does not require *a priori* assumptions regarding the molecular motion. The vHcf further contains the complete dynamic information of the ensemble motion and shows how the transient dynamics change over a broad range of displacements and time scales. However, the direct extraction of characteristic quantities is often impeded, since the ensemble dynamics is typically a mixture of several contributions.

In the present work, we collect SMT data (i) over a wide range of time-scales (short exposure times and long recordings), (ii) for a large ensemble of trajectories, and (iii) distributed across all the cytoplasm of the cells. Together with the small statistical errors, this allows for a more comprehensive interpretation of the transient dynamics as compared to some earlier works and provides new insights, in particular with regard to the character of the heavy tails of the vHcfs, that have been recently reported in studies of molecular motion in cells (19, 21). We show how this long time-limit of the distribution serves as a fingerprint of a cell, reflecting the cell’s filament structure as well as the accessible volume for the motor proteins, and which requires a comprehensive data collection according to (i-iii). Comparison to two-dimensional maps of the tubulin network and the motion of the motor proteins thereon further illustrate how tubulin densities and motion characteristics vary across the cell and enable for a direct comparison of their local subcellular values.

As a model system, we monitor the motion of the kinesin motor protein variant Kif5c (part of the Kinesin-1 subfamily), which is regularly found in neuronal cells and which is important for the transport of cargo, such as neurotransmitters for synaptic transmission (22). Kif5c is further required for anterograde axonal transportation of MAPK8IP3/JIP3, the latter being important for axon elongation (23). These motor proteins transport vesicles along the microtubule network. They convert the chemical energy released during hydrolysis of adenosine triphosphate (ATP) into directional steps of several nm. Kif5c has been reported to move several 100 steps (with typical processivity of ~ 1 μm), before the two motor heads detach from the microtubule (24, 25). This long duration and multi-component motion which extends over large fractions of the cell volume, makes this system an ideal candidate for our analysis. Furthermore, since molecules of the kinesin motor family have been extensively characterized by various *in vitro* studies (4, 24–28), it is interesting to probe how this motion is robust against or depends on changes in the biological environment (within and between cells). Previous studies in cells, for instance, found Kif5c to accumulate at characteristic axon sites of the neuronal cells, which was used as a measure of neuronal polarity and axon molecular differentiation (29). Kif5c mutants were found to exhibit enhanced mobility properties compared to the Kif5c wild-type motor, but Kif5c mutants also caused damage to mictrotubule sites (25). Destabilizing and length dependent depolymerization of microtubules was also reported for Kinesin-8 or 13 proteins (30), but is not known for Kif5c motors. Further, motor protein mediated lysosome transport was reported to be significantly impeded by the presence of microtubule–microtubule intersections, which appeared whenever microtubule separation distances were smaller than ~ 100 nm (31).

The manuscript is structured as follows. First, we describe the single molecule tracking experiment including the extraction of molecular trajectories. Afterwards, the theoretical background of our analysis, based on the self-part of the van Hove correlation function is developed. This analysis is thereafter applied to Kif5c motion in living cells. Here, effects of cell environmental changes such as the molecular motor expression in different cell types or glucose level adjustments are compared. The molecular motion characteristic is further set in relation to the local tubulin filament environment. We conclude by discussing our results in context of the existing literature.

## MATERIALS AND METHODS

### Plasmid

A genetically modified Kif5c with mEGFP and HaloTag fused to its C-terminus was used. The Kif5c consisted of the amino acid (1-200) of the Uniprot entry # O60282 - KIF5C_HUMAN_. The vector was of the form: pIRESneo3::Kif5c::mEGFP::HaloTag, with linkers GAATTCACC and GGATCCCTCGAGGGCCATGGCACAGGCTCAACAGGCTCAGGCTCATCA between Kif5c::mEGFP and mEGFP::HaloTag, respectively. The mEGFP structure corresponded to the protein data bank entry 4EUL. (32)

### Cell Culture and Transfection

COS7 and HeLa cells were cultured in DMEM (Dulbecco’s Modified Eagle Medium, 31966047, Thermo Fisher Scientific, Waltham, MA, USA), MCF7 cells in RPMI medium (Roswell Park Memorial Institute 1640 Medium, 61870-036, Thermo Fisher Scientific), both supplemented with 10% FBS (Fetal Bovine Serum, 10500-064, Thermo Fisher Scientific) and 1% penicillin/streptomycin (P0781, Sigma-Aldrich, St. Louis, MO, USA). Cells were cultured at 37 °C, 5% CO_2_ and split once they reached ~ 80% confluency. For cell passaging or sample preparation, the medium was discarded and cells were washed with DPBS (Dulbecco’s Balanced Salt Solution, 14190250, Thermo Fisher Scientific). By incubating trypsin (T3924, Sigma-Aldrich) for around 3 minutes, cells were detached from the flask wall. The enzyme reaction was stopped by adding cell culture medium. Cells were sedimented by centrifugation at 1300 rpm for 5 minutes. The cell pellet was resuspended in fresh medium and ~ 10^5^ of cells were transferred into a 3.5 cm glass bottom dish (6160, MoBiTec, Göttingen, Germany) with supplemented medium. For Kif5C-mEGFP imaging the next day, cells were transfected. For each glass bottom dish 50 μl Opti-MEM (11058 – 021, Thermo Fisher Scientific) were mixed with 300 ng of the plasmid and 1.2 μl Viafect (E4981, Promega, Walldorf, Germany). After 30 minutes, this transfection solution was added with 500 μl Opti-MEM (+ 10% FBS and 1% penicillin/streptomycin) to the cell. The transfection medium was replaced by the cell culture medium after 3h. Before imaging, the medium was exchanged to Leibovitz’s L-15 medium (21083027, Thermo Fisher Scientific; supplemented with 10% FBS and 1% penicillin/streptomycin) to ensure the correct pH value was maintained during the measurement.

For tubulin fluorescent staining, the Tubulin Tracker Deep Red (T34077, Thermo Fisher Scientific) that binds via docetaxel to the microtubule was used. The stain was applied according to the manufacturer’s protocol.

### Variation of Glucose Concentration

Glucose surplus condition: to investigate how a surplus of chemical energy (e.g. adenosine triphosphate (ATP)) influences Kif5c dynamics, 100 mM of glucose (D-(+)-glucose monohydrate, 16301-1KG, Sigma-Aldrich) was added to the medium and cells 4 h before imaging as well as during the recording. Starvation condition: To ensure cell are in a starved state, we followed the protocols of publications that show that intracellular ATP levels decline. (33–35) Precisely, for imaging Kif5c under energy deficiency, the medium was exchanged to DMEM without glucose and pyruvate (A14430-01, Thermo Fisher Scientific) 8 h before the measurement. This medium further lacked other substrates which support the synthesis of ATP, such as fructose or mannose as well as the mitochondrial substrates lactate, *β*-hydroxybutyrate, and acetate. The medium was supplemented only with 1% penicillin/streptomycin. While starved cells are known to undergo apoptosis in case of heavy nutrient deprivation (36, 37), we checked that cells were proliferating over the time course of the measurements.

### Microscope Settings for Single Molecule Tracking

Kif5c motor motion was recorded on an epifluorescence microscope (IX73, Evident, Shinjuku, Tokyo, Japan) equipped with a 100x oil objective (NA 1.49, UAPON100XOTIRF, Evident) and suitable filters for mEGFP detection (excitation filter F39-483 and emission filter F37-527 from AHF, Tübingen, Germany). The Photometrics Prime 95B sCMOS camera (Photometrics, Tucson, AZ, USA) was used for fluorescence signal detection. This resulted in an effective pixel size of 110 nm. Movies were recorded over 1000 frames at acquisition times of 25 ms (glucose experiments) or 50 ms (cell lines experiments). For every cell, fluorescence images of the mEGFP signal and the corresponding bright field image were recorded.

### Single Molecule Tracking Algorithm

Detection of molecular motor trajectories was realized using the MATLAB program u-track 2.0 from Jaqaman et al. (12). As input parameters, the acquisition time, the fluorophore type (GFP), the central absorption (482 nm) and emission wavelength (525 nm) of the dye, the objective numerical aperture (1.49) as well as the pixel size (110 nm) were used. After spot position detection, the software links the detected positions to a trajectory by minimizing a cost matrix of different track parameters e.g. gap closing or splitting of a signal into two. By iterative minimization of the cost matrix, the program optimizes the track detection. Visual inspection of tracks overlayed on raw data confirmed the correct detection of molecular motor trajectories. The analyzed trajectories consisted of at least 100 time points and ≳ 3.000 trajectories per condition (from ≥ 100 trajectories per cell, ≥ 11 cells, and 1-3 different measurement days).

### Calculation of Tubulin Filament Density

To calculate maps of the tubulin filament density distribution within cells, tubulin filaments were detected by fluorescence intensity thresholding. Thereafter, the filament density was determined in the local environment of each pixel by evaluating intensities of the pixel and its neighbouring 8 pixels. From the obtained density map, the density distribution was normalized to 1 by averaging over the upper 10% densities and dividing by this value. Segmentation and processing of the filament data was performed in MATLAB R2025b based on previously published routines (38).

## RESULTS

### Single molecule tracking of Kif5c in living cells

A genetically modified Kif5c with mEGFP fused to its C-terminus was expressed in different eukaryotic cell lines and monitored with an epi-fluorescence whole cell single molecule tracking setup (see Fig. 1A and Methods for details). Movies were recorded over 1000 frames at exposure times of 25 ms or 50 ms to collect SMT data over a wide range of time-scales, with small statistical errors, especially in the long time-limit of the vHcf. Molecular motor trajectories were detected and reconstructed using the MATLAB program u-track 2.0 (12) (see Fig. 1B and Methods for details). The algorithm utilizes global combinatorial optimization problems to (i) link the particle positions between consecutive frames and (ii) to connect the resulting track segments into complete trajectories. The matrices arising during steps (i) and (ii) include costs to link particles between consecutive frames, to close gaps due to temporary particle disappearance, or to merge and split trajectories due to particle proximity. Costs are formulated as functions of distance and intensity, which are subsequently minimized. The obtained solution is the set of most cost effective particle trajectories throughout the movie. The trajectory detection algorithm was highly sensitive to localize the motor protein position and all tested allocations to obtain the molecular motor trajectory appeared to be correct. In order to capture a representative ensemble of motor dynamics within the whole cell, all trajectories exceeding 100 frames were analyzed.

**Figure 1.**
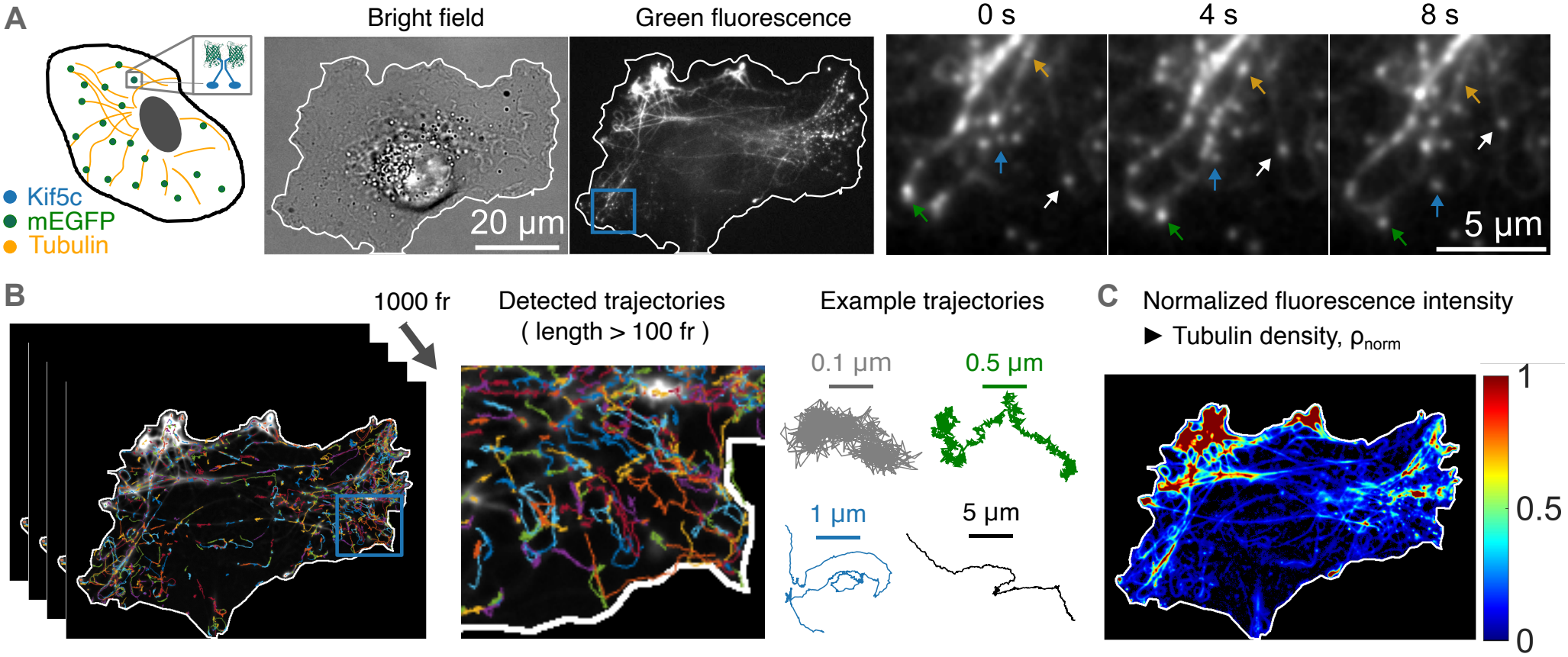
Single molecule tracking (SMT) of Kif5c-mEGFP in living cells. **(A)** Left: simplified scheme of eukaryotic cell with plasma membrane (black), nucleus (gray), microtubules (orange), and Kif5c (blue) fused to mEGFP (green). Center: bright field and mEGFP fluorescence image of a typical COS7 cell. The blue box denotes the region which is magnified at three different points in time (right). Arrows indicate examples of Kif5c motion over time. **(B)** Left/Middle: Kif5c positions are detected and connected to trajectories (see text for details on the algorithm). To obtain representative motion characteristics, the tracking was performed over 1000 frames. Only trajectories of more than 100 frames were analyzed. Right: exemplary trajectories exhibit different motion characteristics including confined motion, diffusion, or directed transport. **(C)** The tubulin density, *ρ*_norm_, is estimated from the normalized fluorescence intensity of the filaments.

### Theoretical background and general characteristics of the motor protein dynamics

In the following, we analyze the motor dynamics on time scales ranging from 0.1 s to 50 s. As we shall see, the time scales of 50 s are almost sufficient for the molecules to explore the available space, i.e. the extent of the cell. The motion of the motor proteins appears to be either along the tubulin filament network or within intermediate regions in the cell cytoplasm. We find this motion to be fully isotropic with no preferred direction that could be caused by an external force.

To study the dynamics of motor proteins in the confinement of the cell, the self-part of the vHcf, *G*_*s*_ (*x* _*α*_, *t*), is well suited. It describes the probability of finding the motor protein at a particular distance *x* _*α*_ after time *t*_0_ + *t* when it was at position *x* _*α*_ at *t*_0_. *G*_*s*_ (*x* _*α*_, *t*) contains the full information about the distribution of single-particle displacements over a wide range of distances and time scales, thereby providing a first-principle approach for further characterization of the motor dynamics. Since our microscopy data are restricted to horizontal coordinates by epi-fluorescence recordings, the following definition of the correlation function and derived quantities are given for two dimensions (2D). While the transport of the molecular motors also takes place along the third, axial dimension within the cell, an estimate shows that the true filament length differs only by a few %. The third dimension is hence neglected. The self-part of the vHcf, *G*_*s*_ (*x* _*α*_, *t*), in *x* _*α*_ direction (with *α* = 1, 2, *x*_1_ ≡ *x*, and *x*_2_ ≡ *y*) is defined by (16)

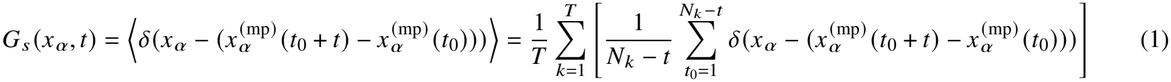

with 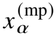 the *x* _*α*_ component of the position of a tagged molecule at different time origins 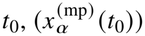, as well as shifted by a time lag 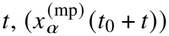. The superscript “(mp)” indicates that the position of a single “marked particle” is considered. The time-displaced difference 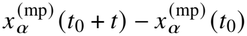 is compared to the distance *x* _*α*_ via the Dirac delta function *δ*(·) in order to obtain one or no contribution to the probability. The triangular brackets denote an average over different time origins *t*_0_ for each *k*th trajectory of length *N*_*k*_. In addition, there is an ensemble average over all *T* detected trajectories. Fig. 2A shows the evolution of *G*_*s*_ (*x* _*α*_, *t*) for different lag times on a log-log scale. Time averaging is important, since experimental trajectories are finite, heterogeneous, and unevenly sampled across dynamical states. High motion heterogeneity may further influence the value of the search radius, which is used in most tracking algorithms to connect point localizations to full trajectories (11, 12, 39). Overall, the mentioned effects may lead to initial probability drifts toward either a too slow or a too fast motion, which diminishes with sufficient time averaging.

**Figure 2.**
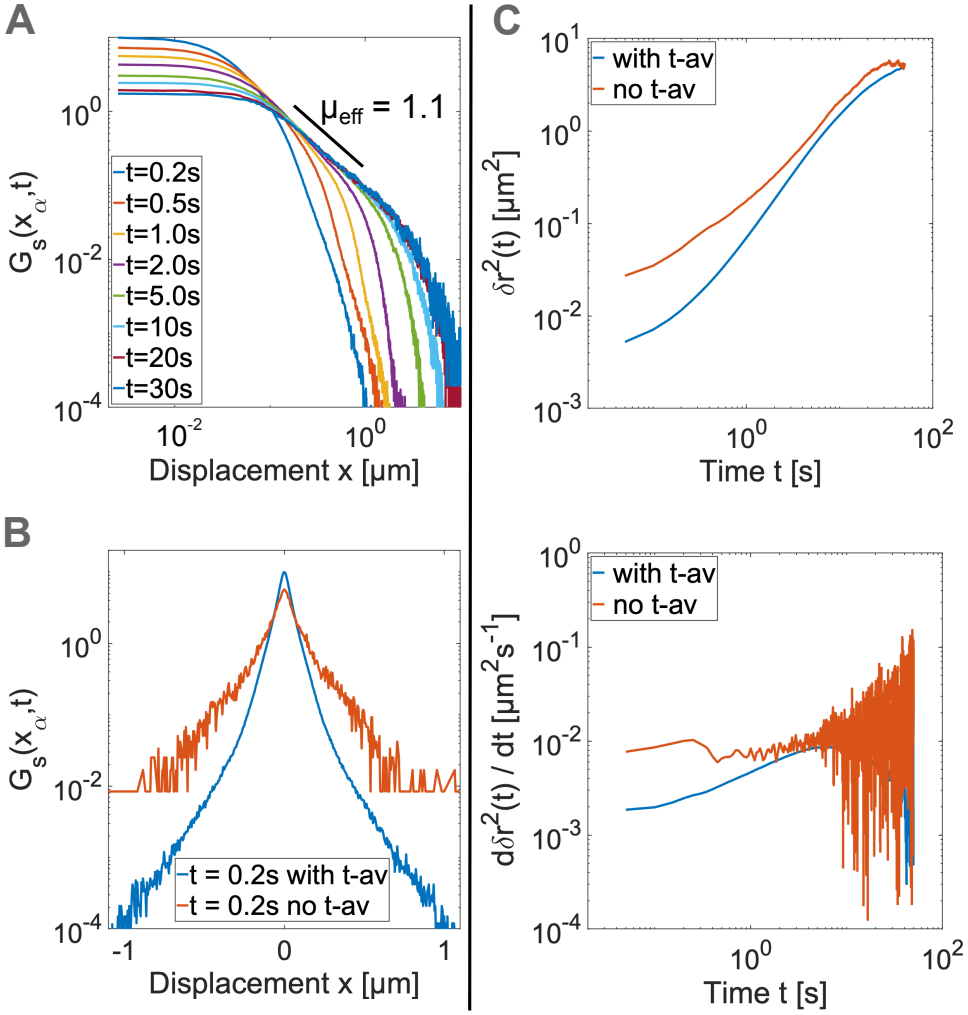
General characteristics of the trajectory analysis. **(A)** One-sided self-part of the van Hove correlation function, *G*_*s*_ (*x* _*α*_, *t*), computed from the measured trajectories for different lag times *t*, shown on a double log scale. The shape of the curves converges towards a limit behavior for long lag times. **(B)** Exemplary *G*_*s*_ (*x* _*α*_, *t*) at *t* = 0.2*s* with and without time averaging. **(C)** Mean squared displacement, *δr*^2^ (*t*), (top) and its temporal derivative, *dδr*^2^ (*t*)/*dt*, (bottom) with and without time averaging.

For our case, we qualitatively probed the trajectory heterogeneity (see SI Fig. 1) and found that molecular motors exhibiting a directed motion would leave the observation volume after 5-10 s, while motors exhibiting a more localized motion remain within the field of view for longer times up to the total duration (1000 frames = 50 s) of the recording. Such change in the characteristics of the ensemble data is well-known and has been reported before (40). When time-averaging is omitted, i.e. *t*_0_ ≡ 1 (see Figs. 2B,C), or when the time origin *t*_0_ starts at values > 1 (see SI Fig. 2) the shape of *G*_*s*_ (*x* _*α*_, *t*) has not reached its stationary shape, since the statistics is low, the ensemble of trajectories is changing, or since the search radius of the trajectory detection algorithm had not reached its average value. For these short lag times, the parameters describing the vHcf are transient, effective quantities which cannot be interpreted further. However, when a large ensemble of trajectories (here several 1000) over a wide range of time-scales is measured and statistical noise is reduced, the shape of *G*_*s*_ (*x* _*α*_, *t*) becomes stationary. Indeed, in the long time limit the vHcf and the MSD converge to such a shape, which can be further interpreted (see Fig. 2A,C).

As we shall see in the following, the self-part of the vHcf shows a characteristic shape for the motion of motor proteins in the cell (see Figs. 2A and B). Via this shape, the vHcf directly provides insights into the molecular dynamics being:

- Gaussian - in case of pure diffusion,
- non-Gaussian - for heterogeneous dynamics; or here the appearance of heavy tails from directed and other non-diffusive motion contributions, or
- multimodal - in case of a switching between discrete states.

Changes over time and asymmetries further indicate a switching of the motor motion between different states (processive, paused, diffusive) as well as contributions of the directed/ballistic type of motion, respectively. Further, from the maximum displacement the vHcf exhibits on short lag times (where confinement effects of the cell boundary are still negligible), the speed of the fastest, most directed moving motor can be read off. E.g. Fig. 2A shows the evolution of *G*_*s*_ (*x* _*α*_, *t*) for different lag times on a log-log scale. For short lag times (t = 0.2-2s) the distribution ends at a displacement cut-off of around 1-2 *μ*m, due to the maximum speed the motors can exhibit.

Interestingly, in the long-time limit, say for *t* ≳ 20 s, we find that the vHcf approaches a stationary distribution, that acts as a kind of fingerprint of each cell. Here, signatures of confinement due to the cell boundary and intracellular crowded environment become visible. From this stationary shape, we find a heavy tail of the vHcf at intermediate displacements (*x* ∈ [50 nm, ≈ 2 *μ*m]) which decays algebraically, i.e., *G*_*s*_ (*x* _*α*_, *t*) ∝ *x*^−*μ*^ with a positive exponent *μ* and converges to a cell type specific exponent (see below), as the lag time increases. Such a power-law decay has been observed before for confined particles, where the confining element also affects the particle motion (see e.g. Wada et al. (41)). This is in contrast to earlier reports, where the tails of the distribution have been interpreted as exponentially decaying heavy tails (18, 20, 21). It should be noted, that the observation of non-exponential tails requires a sufficiently large signal-to-noise ratio to enable the measurement and interpretation of *G*_*s*_ over the shown four orders of magnitude (42). Under the assumption that the system showing such an algebraic tail is infinitely extended, *μ* has been interpreted as the characteristic exponent of Lévy flights, where 1 < *μ* ≤ 3. (43) Here, a smaller *μ* corresponds to a larger directionality of the trajectories (44) and assumes an optimized value depending on the properties and function of the system (45). In a finite system like a cell, however, the asymptotic regime with exponent *μ* cannot be reached. Rather, a power law with an effective exponent, *μ*_eff_, is obtained. Furthermore, unlike a previous interpretation (see (19)), the observed tails of the vHcf are not associated with glassy dynamics, but with the motion of motor proteins along and in between the filament network, which is confined by the outer membrane of the cell. Due to the confinement, there is not only the algebraic decay of the vHcf at intermediate times, but it also drops rapidly at large displacements (Fig. 2A) with all vHcfs converging to a limit of ~ 10 *μm* for long lag times (*t* → ∞). This behavior manifests the confinement of the protein motion, which generally is the cytoplasm itself, whereas here, in addition, the cell boundary acts as a hard wall. As this gives rise to a stronger confinement, also a stronger, exponential decay arises, as previously reported (see e.g. (46)).

A commonly used approximation for the self part of the vHcf is to assume a Gaussian shape (47–49)

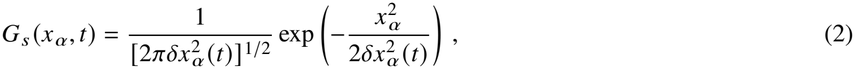

with 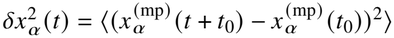, the one-dimensional mean squared displacement. This Gaussian form is exact, e.g., in the case of normal diffusion for a particle in a fluid on all time scales as well as in the case of ballistic thermal motion on ultra-short time scales (48). Fig. 2B shows that the vHcf exhibits high agreement with the Gaussian approximation at short displacements and timescales, while at larger values, deviations appear, indicating contributions from various forms of motion. In order to characterize arbitrary distributions (Gaussian or non-Gaussian), the first two moments of *G*_*s*_ (*x* _*α*_, *t*) are important quantities. The *n*^*th*^ moment of *G*_*s*_ (*x* _*α*_, *t*) is defined by

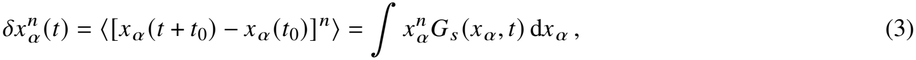

The first moment is non-zero, whenever the motion of a particle is spatially anisotropic, as for a directed drift motion of a particle with a constant velocity, *v*. In the latter case, the first moment is *δx* _*α*_ (*t*) = *vt*. As shown in SI Fig. 3, for our systems, the first moment is always zero within the statistical error. This indicates that there is no preferred direction for the motion of the molecules, as expected. The second moment is the one-dimensional MSD. The radial MSD, here for a two-dimensional plane, is given by

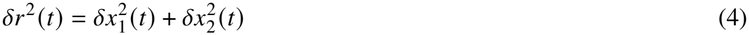

**Figure 3.**
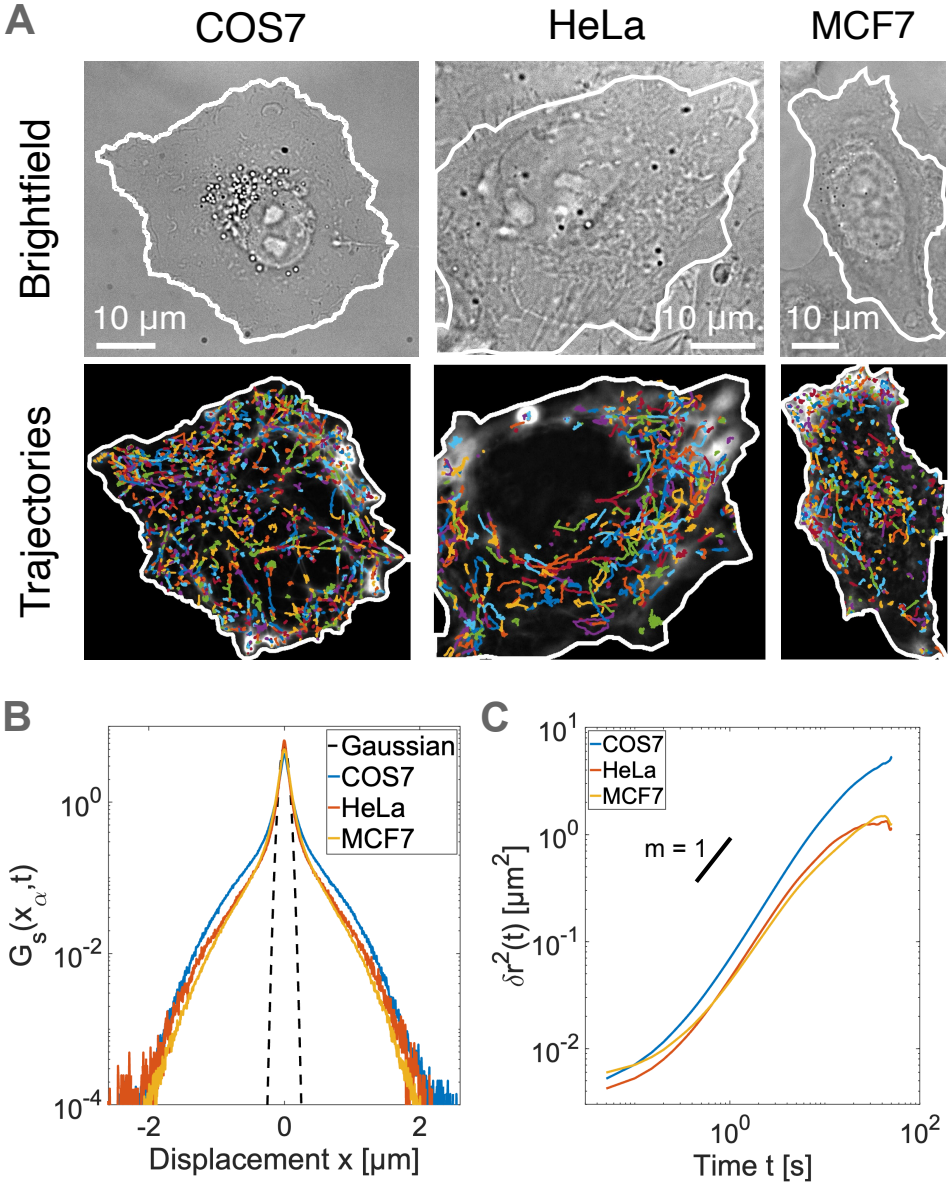
Kif5c motion as a function of the cellular environment. **(A)** Examples of bright-field and fluorescence images with detected trajectories for COS7 (left), HeLa (middle) and MCF7 (right) cells. **(B)** Two-sided *G*_*s*_ (*x* _*α*_, *t*) of the three cell types at *t* = 2 s. For comparison, *G*_*s*_ (*x* _*α*_, *t*) of a pure Gaussian motion is indicated by the dashed line. **(C)** Mean squared displacement, *δr*^2^(*t*), for molecular motors of the three cell types.

In the special case of a diffusive process in 2D, the radial MSD depends linearly on time, according to the well-known expression with diffusion coefficient *D*:

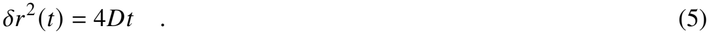

We note that we do not consider higher moments of *G*_*s*_ (*x* _*α*_, *t*), i.e. 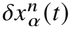 with *n* > 2, in the following. Due to the confinement and the complex heterogeneous environment in the cell, there are large deviations from a simple Gaussian behavior for the whole considered time range. The higher moments, from which skewness, kurtosis or the non-Gaussian parameter can be obtained, are hence more difficult to interpret and their analysis is left out.

Fig. 2C shows the mean squared displacement (MSD = *δr*^2^). Here, the exponent of the *δr*^2^ time dependence changes continuously with lag time. More precisely, for small lag times, *δr*^2^ increases superlinearly, indicating larger contributions from the directed motion. However, no extended interval with a linear or quadratic dependence exists, whereas the motion of the molecular ensemble cannot be categorized into regimes of unique diffusion or directed motion, respectively. Rather, on intermediate time scales, the dynamics are a complex mixture of varying contributions of the motion gaits. At lag times *t* of ~ 10 s the saturation of *δr*^2^ sets in, representing the motion confinement by the cell (in accordance with the sharp cutoff of *G*_*s*_ at large time-scales). Finally, the temporal derivative of *δr*^2^ in Fig. 2C indicates, how the characteristics of the motion is changing over time. The increased MSD values, observed at short lag times without time averaging, arise from the ensemble changes discussed for *G*_*s*_ (*x* _*α*_, *t*) above and disappear by the time averaging procedure.

### Analysis of the motor protein dynamics

In order to probe how the molecular motor motion is influenced by the cellular environment, we analyzed the motion for the following conditions: first, we chose the three mammalian cell lines COS7, HeLa, and MCF7, as they exhibit a pronounced, yet sufficiently loose network of tubulin filaments, enabling different modes of molecular motion. Second, we altered the culture conditions of COS7 cells towards starvation or glucose surplus conditions, to investigate its influence on the motor dynamics. In the following, we discuss the Kif5c motion characteristics in context of the underlying tubulin density for all cases.

### Influence of the cellular environment

Fig. 3A shows typical recordings of COS7, HeLa, and MCF7 cells along with the detected molecular motor trajectories. All vHcfs (shown here for lag times *t* = 2 s in Fig. 3B) exhibit the heavy-tailed, non-Gaussian shape as discussed above. While for HeLa and MCF7 cells the functions *G*_*s*_ (*x* _*α*_, *t*) agree very well quantitatively, slightly higher *G*_*s*_ (*x* _*α*_, *t*) values are measured at intermediate displacements (0.5 − 1 *μ*m) for COS7 cells. The calculated *δr*^2^ functions, see Fig. 3C, all increase with varying exponents from sub- to superlinearly with increasing lag time, *t*, before they show the tendency to saturate. For a representation of the vHcfs and MSDs with standard deviation, see SI Fig. 4. Also here, the trends are comparable between the different cell types, where molecular motors in COS7 cells exhibit on average larger MSDs for nearly all lag times. In addition, a slightly earlier leveling off of *δr*^2^ at *t* ≥ 10 s in case of HeLa and MCF7 cells is observed, indicating a somewhat stronger confinement. This may either arise from a slightly smaller diameter of HeLa and MCF7 cells, or from differences in the overall cytoplasmic and tubulin network density.

**Figure 4.**
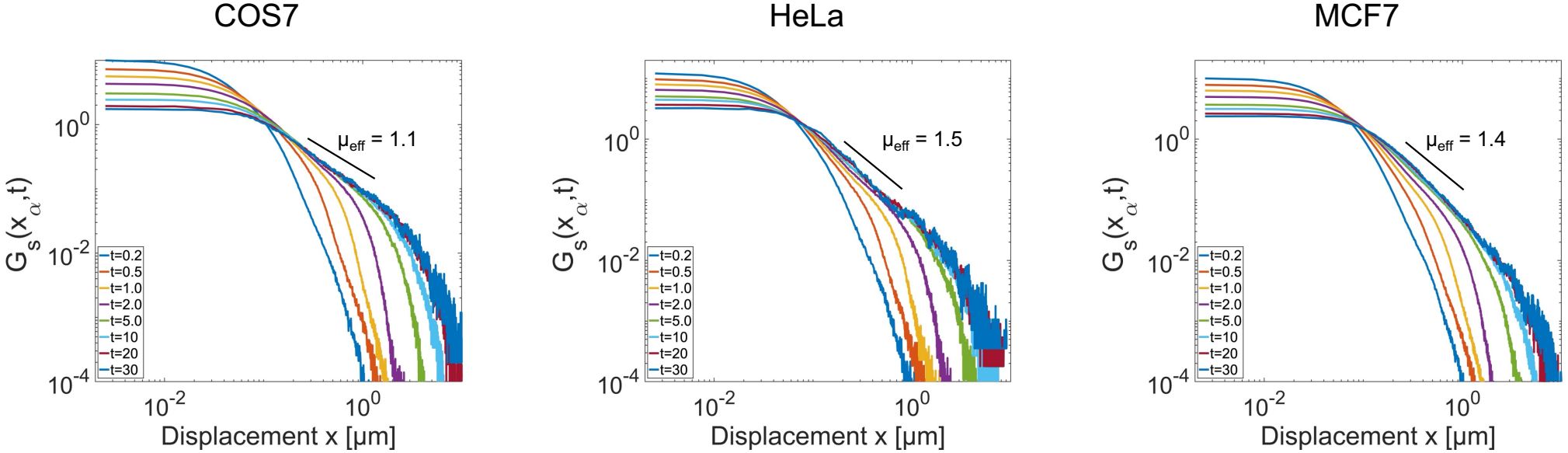
vHCF and cell confinement. Evolution of *G*_*s*_ (*x* _*α*_, *t*) for different lag times between *t* = 0.2 s and 30 s on a log-log scale for COS7, HeLa, and MCF7 cells. For all cells, a heavy tail is observed for intermediate displacements (*x* ∈ (50 nm, ≈2 *μ*m)) which decays algebraically and converges to a cell type specific exponent *μ*_eff_ as the lag time is increased. For *x* ≳ 2 *μ*m, a rapid drop of the stationary distributions to zero is observed.

The log-log plots of *G*_*s*_ (*x, t*) and their evolution in time for all cell types are shown in Fig. 4. In each case, an almost stationary distribution is reached for times *t* ≳ 10 s. These stationary distributions illustrate the probability of finding a tagged particle at a certain location in the cell and no longer depend on the initial positions of the tagged particles. The stationary distribution for the different cell types can be effectively described by an algebraic decay, 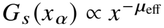, for *x* _*α*_ ≳ 100 nm, followed by a rapid drop to zero for *x* _*α*_ ≳ 2 *μ*m. The effective exponent *μ*_eff_ slightly varies from cell to cell in the range 1.1 ≤ *μ*_eff_ ≤ 1.5. In principle, the stationary distribution *G*_*s*_ (*x* _*α*_) characterizes the specific heterogeneous environment within the cell along with the cell boundary. As such, it can be seen as a fingerprint of the accessible space for the motor proteins in the cell, where a smaller exponent corresponds to a more unconfined motion.

To obtain further insights in how the tubulin network within cells affects the molecular motion characteristics, we performed a whole cell analysis of the tubulin distribution in comparison to the detected trajectories. Fig. 5 upper row shows examples of two-dimensional maps of the normalized tubulin density, *ρ*_norm_, and the motor protein mean-squared displacement, *δr*^2^, in cells for a direct comparison of their local value and heterogeneity inside the cell. Figs. 5A,D, and G show the normalized tubulin density distribution for the different cell lines (see the Methods section for a description of the tubulin network detection and analysis). The tubulin network is heterogeneously distributed inside all cells, often exhibiting regions of low density around the nucleus and regions of higher filament density towards the cell edges. In addition, in SI Fig. 5 histograms of the normalized tubulin density distribution analyzed for all cells per condition are shown. The tubulin density below trajectories typically exhibit higher density values, indicating, that molecular motor trajectories are primarily found on or close to the tubulin filaments and less often in the large interspace between them. Interestingly, in case of COS7 cells, only very few high filament densities are detected, hence in case of HeLa and MCF7 cells, the fraction of higher filament densities increases.

**Figure 5.**
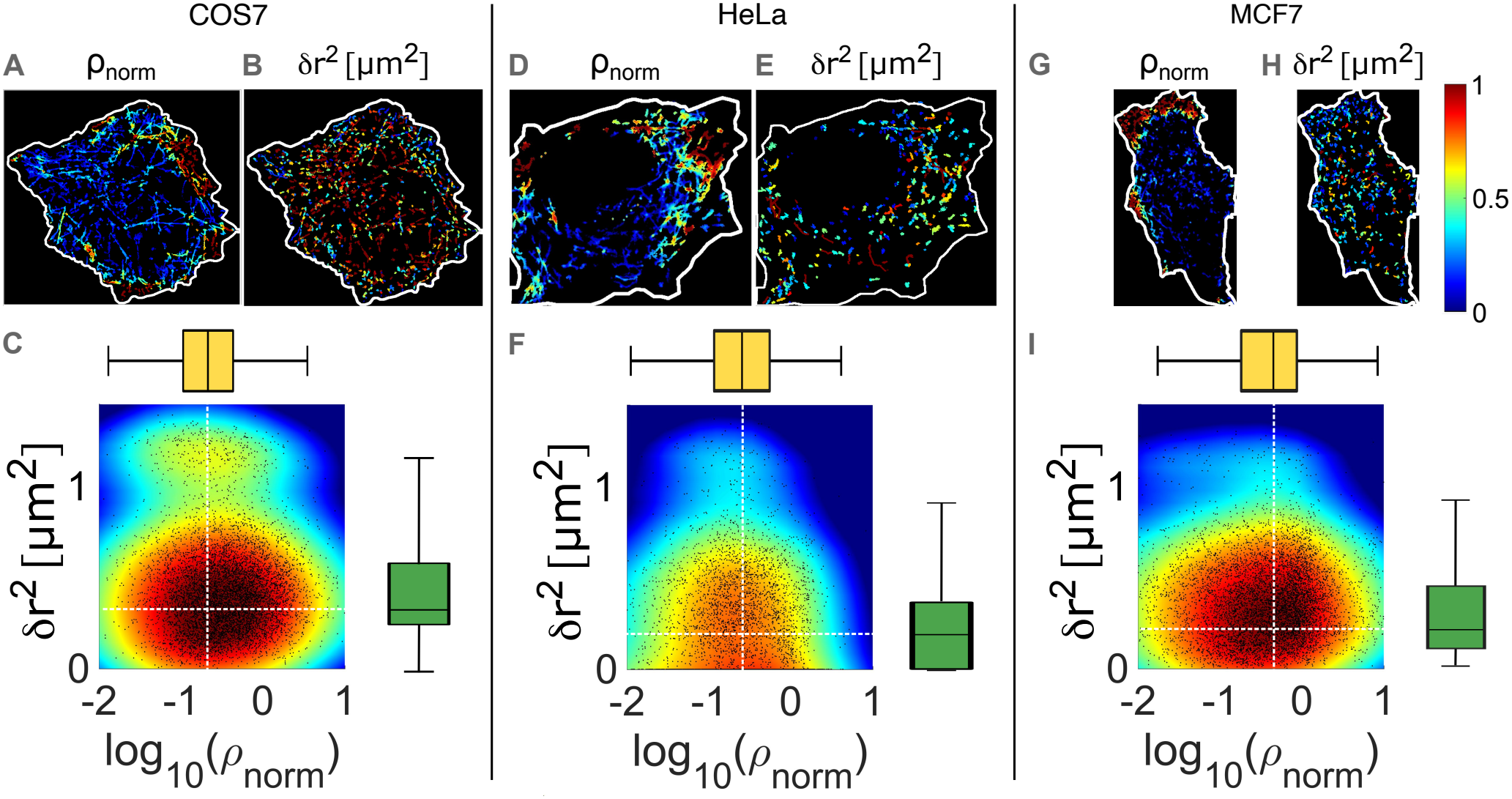
Molecular motor motion as function of tubulin density - comparison of cell types. (A), (D), (G) Example images of the normalized tubulin density, *ρ*_norm_, below the detected trajectories for COS7 (left), HeLa (middle) and MCF7 (right) cells. Cells are identical to those in Fig. 3. See Fig. 3 for cell sizes.). (B), (E), (H) maps of *δr*^2^ after *t* = 2 s for the detected trajectories within the cells (color code in [*μm*^2^]). The color bar applies to all images in the 1st row. (C), (F), (I) show scatter plots of *δr*^2^ values versus *ρ*_norm_. Due to the large spread in tubulin density values, a logarithmic scale for *ρ*_norm_ was chosen. The rainbow color code here indicates the point density from low (blue) to high density (dark red) values. The white dashed lines indicate the median of the box plots of the scattered data. Number of data points *N* = 5809 (COS7), *N* = 3004 (HeLa), *N* = 5210 (MCF7).

Next, we evaluated *δr*^2^ at *t* = 2 s for all detected trajectories within the cell. Figs. 5B, E, and H show maps of *δr*^2^ values for the detected trajectories within the example cells. In regions of lower tubulin network density (see Figs. 5A, D, G), often higher *δr*^2^ values are found. As expected, regions of lower tubulin density also exhibited trajectories which are visually more directed.

According to their red color, a *δr*^2^ of ~ 1 *μ*m^2^ /after 2 s is obtained. If this was a purely directed motion, this would correspond to a motor speed of 500 nm/s and agrees very well with the average speeds reported for molecular motors, amounting to 280 − 550 nm/s (see Ref. (50)). In regions of higher tubulin density, often spot-like trajectories are detected. Here, the blue color of the trajectories refers to a *δr*^2^ of ~ 0.1 − 0.3 *μ*m^2^/ after 2 s. If this was a pure diffusive motion, these *δr*^2^ values would correspond to very small diffusion constants of *D* = 0.01 − 0.04 *μ*m^2^/ s. Since free diffusion in the cytoplasm was previously reported to lie in the range of some *D* ~ 0.1 *μ*m^2^/ s (10), the effective diffusion constant stated above indicates a stronger cytoplasmic confinement. The microtubulin network may also contribute to this confinement, as Bálint *et al*. (31) reported the motor protein mediated lysosome transport to be significantly impeded, whenever microtubule separation distances were smaller than ~ 100 nm.

The *δr*^2^ values - here from trajectories of all cells per condition - were further plotted against the normalized tubulin density values, see Figs. 5C, F, I. Interestingly, the center of mass of the plotted distributions shifts between the different cell lines. In case of COS7 cells, the *δr*^2^ exhibits a large fraction of values centered around 0.3 *μ*m^2^ corresponding to a motion which is primarily subdiffusive / confined and a second fraction around 1.1 *μ*m^2^ which is governed by a directed motion. In case of HeLa and MCF7 cells, the dominant fraction is shifted to lower *δr*^2^ values around 0.1 − 0.2 *μ*m^2^ and slightly higher tubulin density values (note, the *log*_10_ scale). In addition, the fraction of trajectories which are governed by a directed motion (*δr*^2^ ~ 1.1 *μ*m^2^) diminishes. This is in line with the absolute value of the algebraic exponent of the heavy tail reported, which becomes larger for cell types with higher network densities, corroborating the finding of a less confined and more directed motor motion in COS7 cells. An increase of the exponent values for the case of a less directed motion was also reported earlier for the flight lengths of foragers (44). Consistent with the vHCF analyses in Figs. 2 and 3, COS7 cells allow for the highest molecular motor mobility, with stronger tubulin network or other confinement imposed constraints in HeLa and MCF7 cells.

### Influence of the glucose concentration

Having elucidated the structural effects on the motor protein dynamics in different cell lines, we now turn our attention to metabolic influences. A change in glucose concentration is chosen as parameter, as this is well-known to affect the concentration of adenosine triphosphate (ATP) in cells (51–53), which is the fuel driving the molecular motor motion. COS7 cells are used for this study. Fig. 6A gives an overview over typical microscopy images and detected trajectories used for the analysis, for a regular culture, during starvation, and during glucose surplus culture conditions (see Methods for details). Examples of vHcfs of the differently cultured cells at lag times *t* = 2 s are shown in Fig. 6B. Here, again, the strong deviation of *G*_*s*_ (*x* _*α*_, *t*) from a pure Gaussian shape toward larger displacements arise from contributions of the directed and other non-diffusive motion. The slightly higher *G*_*s*_ (*x* _*α*_, *t*) values in case of regular culture and glucose surplus conditions cannot be attributed to a less confined intracellular space in comparison to starvation conditions, as discussed below. Instead, the slightly lower probability for smaller displacements in case of starvation may arise from the shortage of ATP and a slowed molecular motor motion.

**Figure 6.**
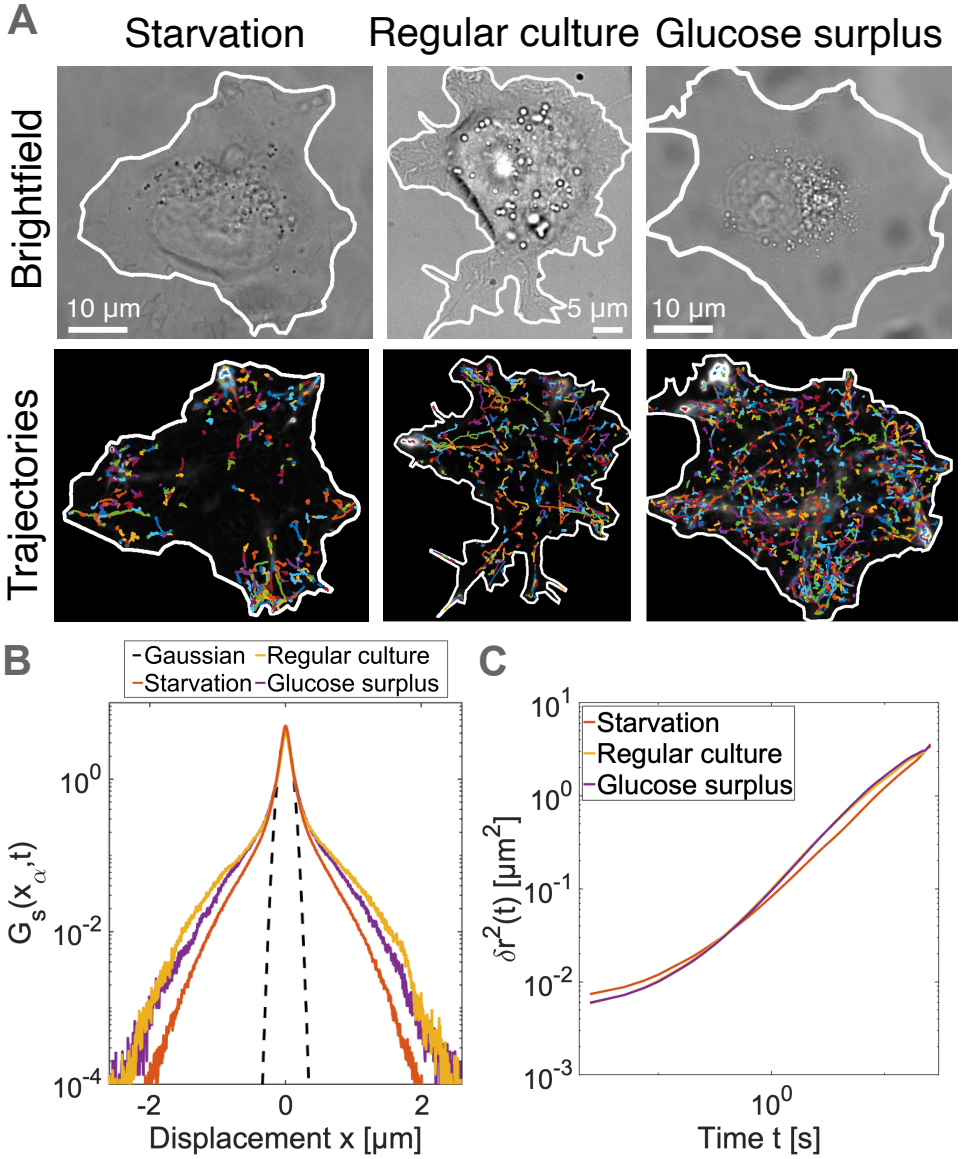
Kif5c motion as a function of the glucose level. **(A)** Examples of bright-field and fluorescence images with detected trajectories for starved (left), regular culture (middle) and glucose surplus (right) conditions. **(B)** Two-sided *G*_*s*_ (*x* _*α*_, *t*) of the three conditions at *t* = 2 s. For comparison, *G*_*s*_ (*x* _*α*_, *t*) for a pure Gaussian motion is indicated by the dashed line. (C) Mean squared displacement, *δr*^2^(*t*) for molecular motors of the three glucose level conditions.

The evolution of *G*_*s*_ (*x* _*α*_, *t*) for different lag times between *t* = 0.2 s and 20 s on a log-log scale is found in Fig. 7. Again, the heavy tail appearing at intermediate displacements (*x* ∈ [50 nm, ~ 2 *μ*m]) decays algebraically, i.e., 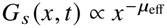 with a positive exponent *μ*_eff_ ~ 0.9 − 1.2. The sharp cutoff around *x* ~ 10 *μm* signifies the maximum displacement, the motor proteins can explore within the confinement of the cell. Here, the cutoff is identical for the measured conditions and also the exponent *μ*_eff_ changes only slightly, indicating similar displacement properties for the motor proteins, irrespective of the surrounding conditions.

**Figure 7.**
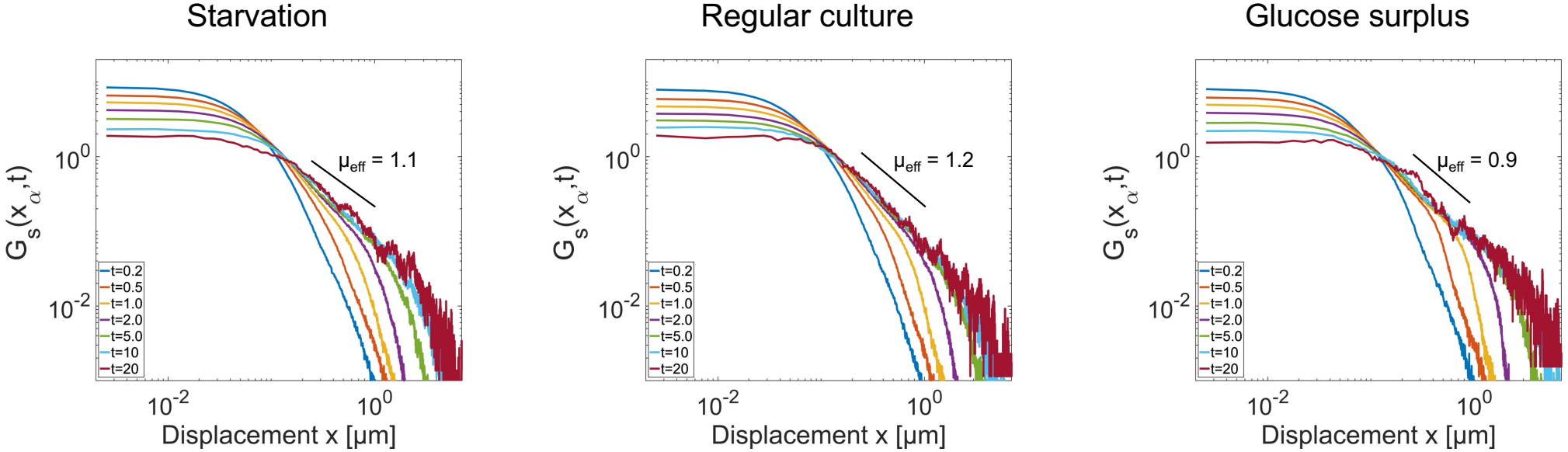
vHCF and cell confinement. Evolution of *G*_*s*_ (*x* _*α*_, *t*) for different lag times between *t* = 0.2 s and 20 s on a log-log scale for starvation, regular culture, and glucose surplus conditions. For all conditions, a heavy tail is observed for intermediate displacements (*x* ∈ (50 nm, ≈2 *μ*m)) which decays algebraically and converges to a condition specific exponent *μ*_eff_ as the lag time is increased. For *x* ≳ 2 *μ*m, a rapid drop-off of the stationary distributions to zero is observed.

Fig. 6C shows the calculated *δr*^2^ functions, which increase with varying power from sub- to superlinearly with increasing lag time *t*, due to the complex mixture of contributions from a diffusive and directed type of motion. In accordance with the similar vHcfs, the trends are comparable between the different culture conditions, with only small changes arising for different temporal regimes: molecular motors in case of regular culture and glucose surplus conditions exhibit smaller *δr*^2^ for short lag times, and larger *δr*^2^ for long lag times in comparison to starvation conditions. Largest differences between the conditions exist around *t* ~ 2 s, which is the time point used for further analyses.

While the ensemble analysis reflects very well the general molecular motor behavior, additional insights are obtained by analyzing the individual trajectories for the different culture conditions in context of the tubulin network. Figs. 8A, D, G as well as the tubulin density histograms in SI Fig. 5 show that the average filament number and density increase substantially from the case of cell starvation to regular culture to glucose surplus conditions. For the detected trajectories on the tubulin network a shift toward higher *ρ*_norm_, with largest values occurring in case of glucose surplus conditions, is also obtained (see SI Fig. 5). As for the different cell lines, we thus infer that molecular motors are primarily bound or located close to the filaments. A decreased filament density in case of cell starvation was also seen in previous works, where cells in response to prolonged glucose starvation degraded cellular components that act as energy reserve (54, 55). Cellular nutrient excess, on the other hand, was shown to increase microtubule transport toward the cell periphery and its remodeling thereat (56). However, we are unaware of studies reporting changes of the tubulin density. In Figs. 8B, E, and H, maps of the *δr*^2^ values at *t* = 2 s for the detected trajectories within each cell are shown. As for the different cell lines (see Fig. 5), regions of lower tubulin network density correlate with higher *δr*^2^ values. In addition, regions of higher tubulin density are found at the cell periphery and result in a higher molecular motor confinement. In Figs. 8C, F, and I, the *δr*^2^ values at *t* = 2 s for each trajectory were plotted against their normalized tubulin density values for all cells per condition. In accordance with the tubulin density histograms, the median of the plotted distributions shifts to higher tubulin densities from *ρ*_norm_ ~ 0.15 (starvation), to *ρ*_norm_ ~ 0.2 (regular culture), to *ρ*_norm_ ~ 0.4 (glucose surplus). Interestingly, for regular culture and glucose surplus conditions, *δr*^2^ exhibits a large fraction of values centered around 0.4 *μ*m^2^ corresponding to an effective motion which is subdiffusive. In case of starvation, a single peaked distribution centered around smaller *δr*^2^ values of 0.2 *μ*m^2^ is found. Since in case of the latter, neither the tubulin density values nor the vHcf algebraic exponent indicate a higher confinement, we attribute the smaller *δr*^2^ value to slower subdiffusive motion. Interestingly, only in case of regular culture conditions a second fraction of *δr*^2^ values around 1.1 *μ*m^2^ is found. This fraction belongs to molecular motors which are governed by a directed and fast motion. For the other culture conditions this fast moving fraction is barely existent.

**Figure 8.**
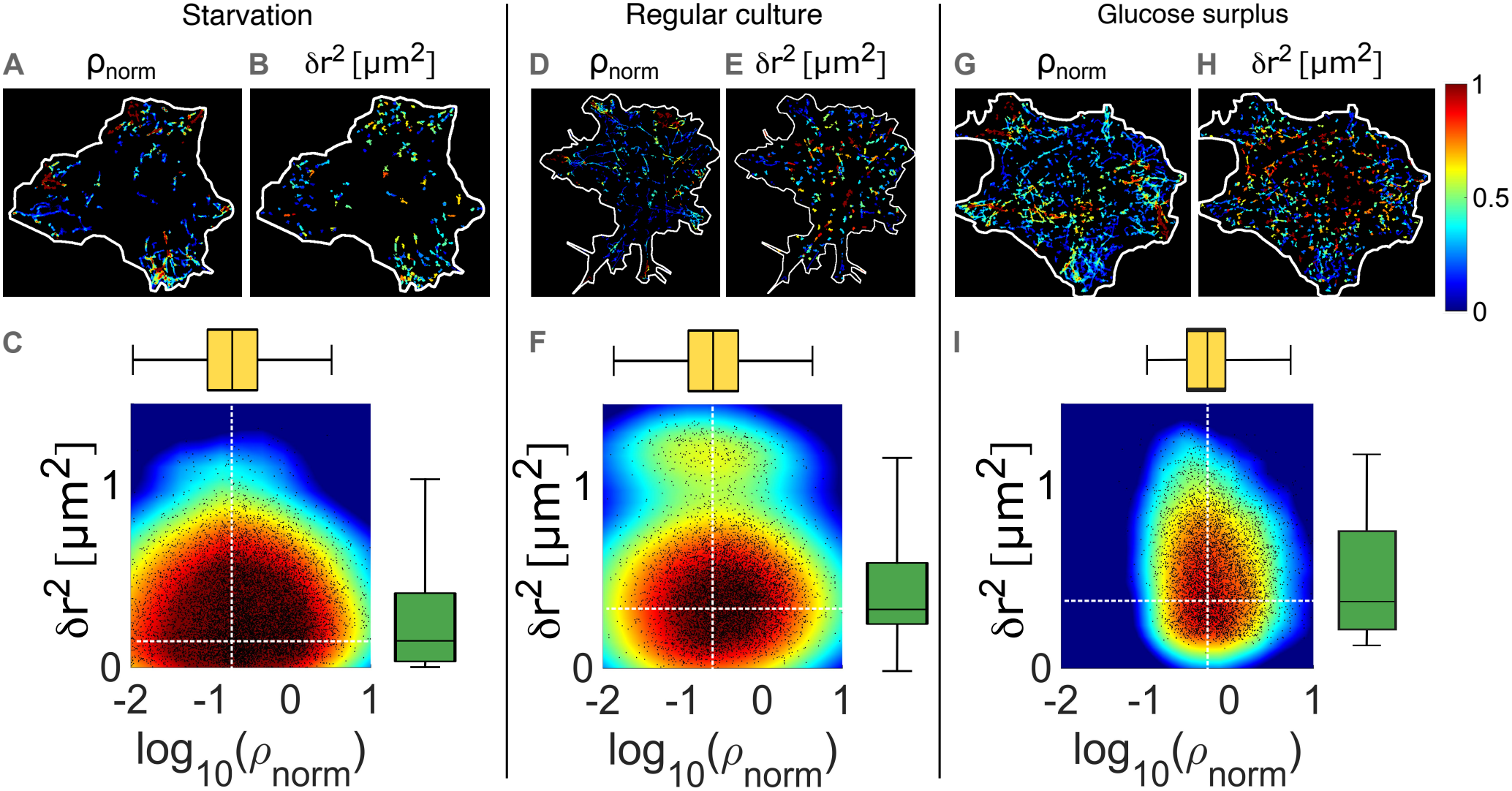
Molecular motor motion as function of tubulin density - comparison of culture conditions. (A), (D), (G) Example images of the normalized tubulin density, *ρ*_norm_, below the detected trajectories for starvation (left), regular culture (middle) and glucose surplus (right) conditions. Cells are identical to those in Fig. 6. See Fig. 6 for cell sizes.). (B), (E), (H) maps of *δr*^2^ after *t* = 2 s for the detected trajectories within the cells (color code in [*μm*^2^]). The color bar applies to all images in the 1st row. (C), (F), (I) show scatter plots of *δr*^2^ values versus *ρ*_norm_. Due to the large spread in tubulin density values, a logarithmic scale for *ρ*_norm_ was chosen. The rainbow color code here indicates the point density from low (blue) to high density (dark red) values. The white dashed lines indicate the median of the box plots of the scattered data. Number of data points *N* = 7900 (starvation), *N* = 5809 (regular), *N* = 3103 (glucose surplus).

## DISCUSSION

From a general point of view, we have shown that the ensemble analysis of the vHcf and its first two moments provides valuable insights into the cellular confinement, limitations arising from the cell boundary, the overall motor mobility, and their variations over a range of time scales. Further analysis of the individual trajectories yields complementary information, about the individual variation of the motor dynamics (e.g. diffusion versus directed motion), as well as about effects of the local environment (e.g. the tubulin density) for specific lag times.

From the data presented here, it has emerged that for an unambiguous interpretation of the motor proteins dynamics in a microtubular network, the vHcf should be calculated not only from measurements over the full cross-sectional area of the cells, but also with a signal-to-noise ratio that enables its determination over approximately four orders of magnitude. This way, the mean square displacement saturates at distances that correspond to the radial cell size, i.e., the typical distance between the nucleus and the outer membrane. This confinement further influences the MSD already at smaller lag times of a few seconds, since a significant fraction of the motor proteins feel the confinement already, due to their proximity to the network edges. As a consequence, there is no extended interval where the motion has a primarily diffusive or a directed character, hence the determination of diffusion constants and velocities from the ensemble analysis is not possible. Rather, the dynamics of the ensemble can be characterized by three parameters, namely (i) the first moment of the vHcf, stating whether the motion is directed or not, (ii) the displacement cutoff which corresponds to the network extension, and (iii) the exponent *μ*_eff_. A denser network as well as shorter, directed ‘runs’ of the motor proteins cause *μ*_eff_ to increase.

To gain disentangled information of the two types of motion, the well-established tools for trace segmentation (13–15, 57, 58) can be used. Although these instruments are not universally valid due to unclear criteria for the classification of the segments as well as their start and end points, one obtains estimated values for the time dependence of the MSD, as well as for the average travel distance for each of the two types of motion, namely randomly oriented and directed.

Remarkably, the qualitative properties of the vHcfs and the MSDs (see Figs. 3B, C and 8B, C) are approximately independent of the cell types and the environmental glucose concentration, indicating the overall motor motion to be highly conserved within the cells. Changes are primarily observed with regard to the fraction of the (sub-)diffusive and directed moving molecular motors. In particular, any shortage or excess of the glucose concentration results in a reduction of the fast moving molecular motors. For glucose surplus conditions, the reduced propagation could arise from a denser cytoplasm, a larger amount of filaments, proteins or cellular compartments which compete for the ATP pool. In addition, motors could block each other along the filaments, similar to a traffic jam. Traffic jams have been reported before, when kinesins exceeded a critical density or when motor dissociation from the microtubule ends was so slow, that it resulted in a pileup (59).

In case of starvation, any shortage of ATP can give rise to a deceleration of molecular motor velocities and their unbinding from the filament, as previously shown in *in vitro* measurements. For example, in case of starved yeast it was found that upon glucose starvation, the macromolecular mobility is dramatically restricted. This confinement cannot be explained by an ATP decrease or the physiological drop in intracellular pH. Rather, our results suggest that the regulation of diffusional mobility is induced by a reduction in cell volume, which severely alters the biophysical properties of the intracellular environment (60). Similarly, nutrient deprivation was shown to halt the movement of large ribosomal subunits, trapping them in a gel-like structure within the cytoplasm of surviving cells. This effect is due to water efflux from cells, causing a decrease in cell volume to half the original volume. This simple physical strategy saves, in a dormant state 10^7^ ATP per second, which is needed for normal protein production (61).

Overall, these observations indicate, that an average density of the filament network and physiological ATP levels serve to maintain cell homeostasis and to optimize the microscopic transport parameters.

## CONCLUSION

In this work, we have analyzed the motion of fluorescently labeled Kif5c motor proteins in cells, varying the context of the subcellular environment. We show that the van Hove autocorrelation function (vHcf) of the displacement distribution is highly valuable to represent the set of detected trajectories, as it provides the full kinetic information of the particle trajectory ensemble. Recording trajectories over extensive time intervals and analyzing the vHcf long-time behaviour resulted in a stationary distribution, which can be seen as “a fingerprint” of the intracellular confinement of the motor proteins. Here, the *algebraic* decay of the vHcf on intermediate displacements yielded characteristic exponents depending on the cell type, but not on glucose concentrations and corresponding to the overall cytoplasmic confinement. The confinement imposed by the cell boundary was readily extracted from the abrupt end of the vHcf for long displacements, however, noting that cell boundary constraints affect the vHcf already on shorter displacements and smaller lag times. Albeit the vHcf does not require any *a priori* assumption about the particle dynamics - unlike other analyses based on individual particle trajectories - the individual trajectory analysis yielded complementary information, such as the motion characteristics (diffusion or transport) and their transient appearance in context of the local tubulin network. Here, a decrease in tubulin densities correlated with larger mean square displacements of the motor proteins and regular culture conditions resulted in the largest fraction of motors moving in a directed manner. The acute tracking and comprehensive analysis of Kif5c motion from a large ensemble of trajectories and from their vHcf distributions, puts earlier work in a new context and shows the importance to scan the motion over a large range of displacements and timescales.

## DATA AVAILABILITY STATEMENT

All data needed to evaluate the conclusions in the paper are present in the paper and/or the Supplementary Materials. Data related to this paper will be shared upon reasonable request.

## AUTHOR CONTRIBUTIONS

According to the CRediT statements:

Conceptualization: CM, JH, TH

Methodology: CW, PH Software: CM, CW

Validation: CW, PH

Formal analysis: CM, CW, JH, TH

Investigation: CM, CW, JH, TH

Resources: CM

Data Curation: CM, CW, JH

Writing-original draft: CM, JH, TH

Writing-review & Editing: CM, JH, TH

Visualization: CM, JH, TH

Supervision: CM, TH

Project administration: CM, JH, TH

Funding acquisition: CM, TH

## ACKNOWLEDGMENTS

CM dedicates this article to the memory of Maxime Dahan^†^ (formerly, Physico-Chimie, Institut Curie, F), who introduced her to the fascinating science of single molecule tracking. We also thank him for providing the plasmid. CM acknowledges financial support from the Freigeist Fellowship and from the Momentum program of the Volkswagen Foundation. The authors also acknowledge funding by DFG (German Research Foundation) and the state of North Rhine-Westphalia for the acquisition of the custom MFIS-SSTR Nikon microscope (A1HD25-NSTORM) within the Major Research Instrumentation program (Art. 91b GG), funding ID INST 208/797-1 FUGG, awarded to CM and Claus Seidel (Physical Chemistry, Heinrich Heine University Düsseldorf).

## SUPPLEMENTARY MATERIAL

An online supplement to this article was uploaded along with the article.

