## Supplementary Information for "Multiscale Analysis of Molecular Motor Dynamics – Probing Effects of Glucose Level and Cell Environment Changes"

[*]Correspondence: cornelia.monzel@pi2.uni-stuttgart.de

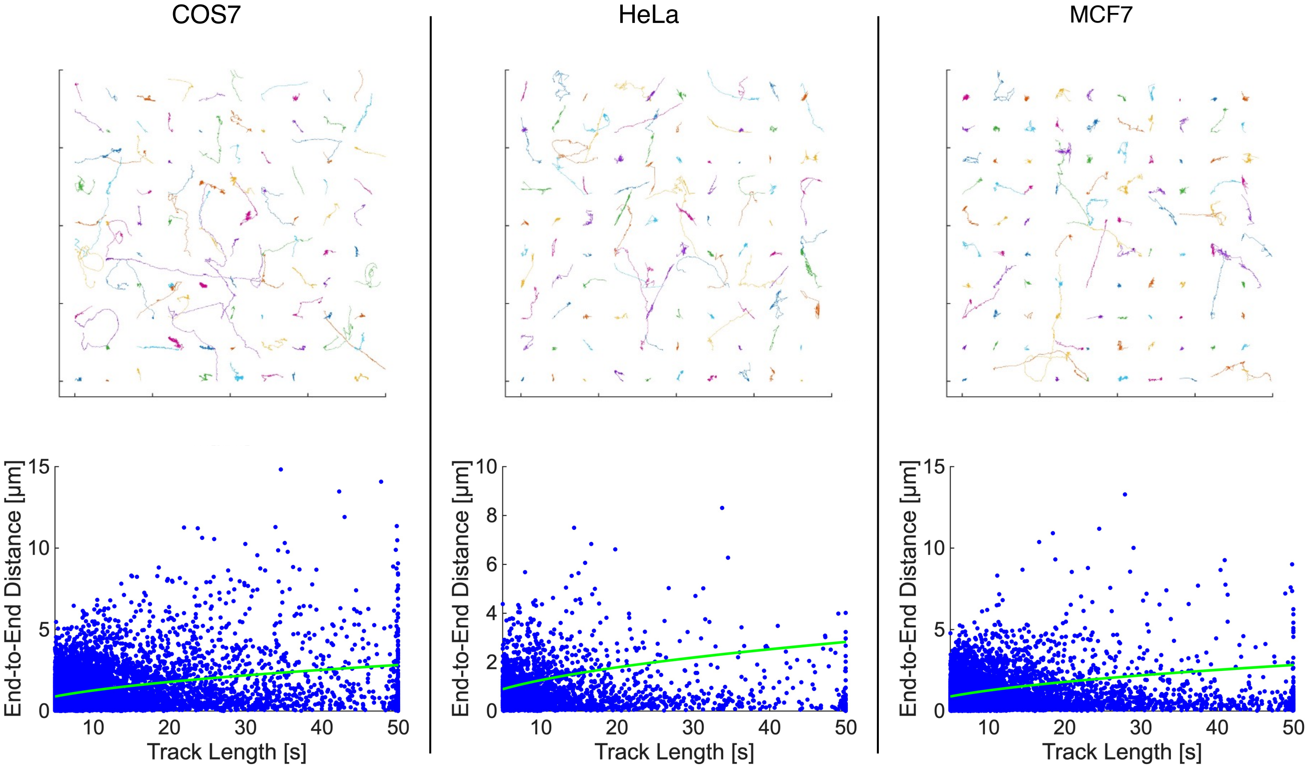


SI Figure 1: **Trajectory distance distributions.** Upper row: 100 example trajectories arranged on a 10x10 grid. (B) End-to-end distance of each trajectory (blue dot) as a function of trajectory length. (Sub-)diffusive processes are expected to exhibit end-to-end distance values up to the green line. The green line was calculated from $\sqrt{4Dt}$ with $D = 0.04\,\mu m^2/s$, the estimated pure diffusion constant and t the trajectory length. More directed modes of motion are expected above the green line. The percentage of dots above and below the green line, respectively, amount to: COS7 cells - 40% and 60% for track lengths < 10s as well as 34% and 66% for track lengths > 20s. HeLa cells - 25% and 75% for track lengths < 10s as well as 20% and 80% for track lengths > 20s. MCF7 cells - 29% and 71% for track lengths < 10s as well as 26% and 74% for track lengths > 20s. Hence, the distribution of motion modes is changing over time by a few percent, with the percentage of (sub-)diffusive trajectories increasing relative to the number of directed trajectories.

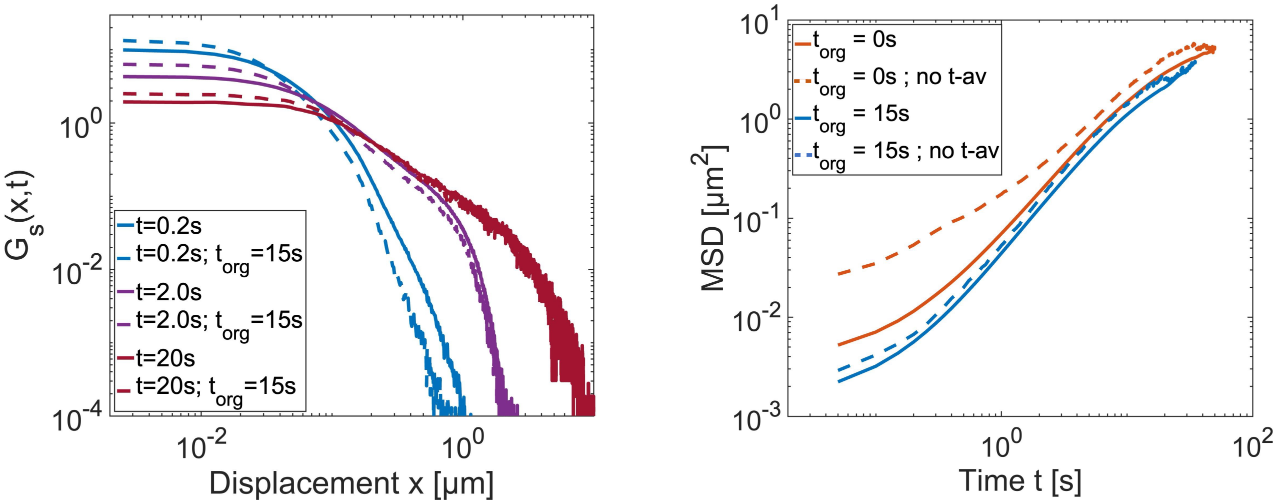


SI Figure 2: **Effect of time origin and time averaging.** The importance of using the correct time origin as well as to perform time averaging is illustrated for the vHcF and the MSD for COS7 cells ($t_{\text{org}}$ refers to the initial $t_0$). The sharp cutoff and the algebraic tail of $G_s$ are in accordance with the saturation of the mean squared displacement (MSD) at large lag times.

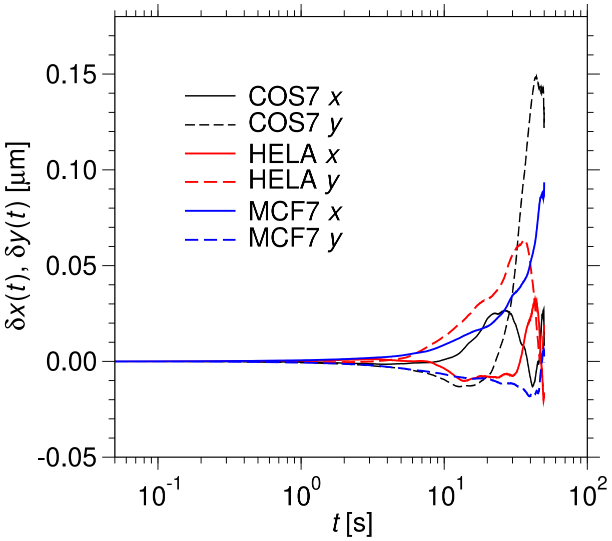


SI Figure 3: **1st moment of the vHcf.** Comparison of cell lines.

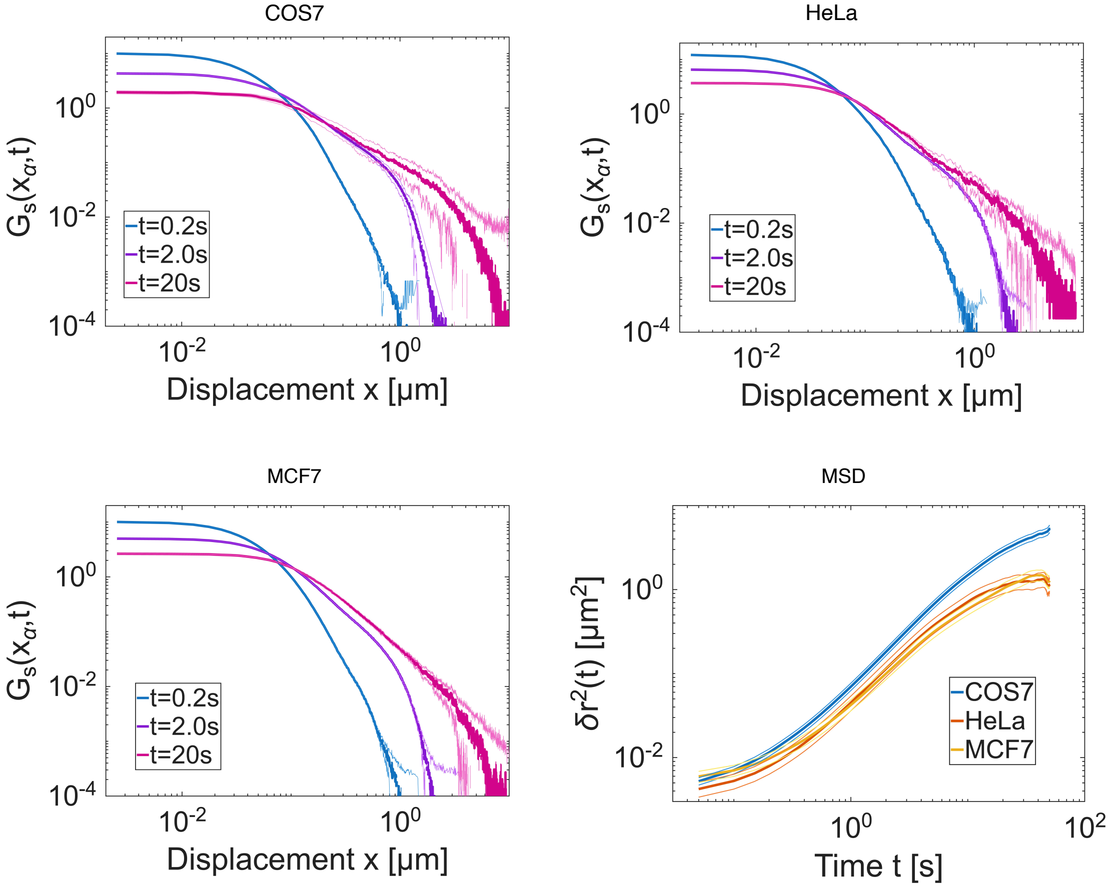


SI Figure 4: **vHcfs and MSDs and their standard deviation for different cell lines.** vHcfs and their standard deviation are given for lag times $t = 0.2s, 2s$, and $20s$.

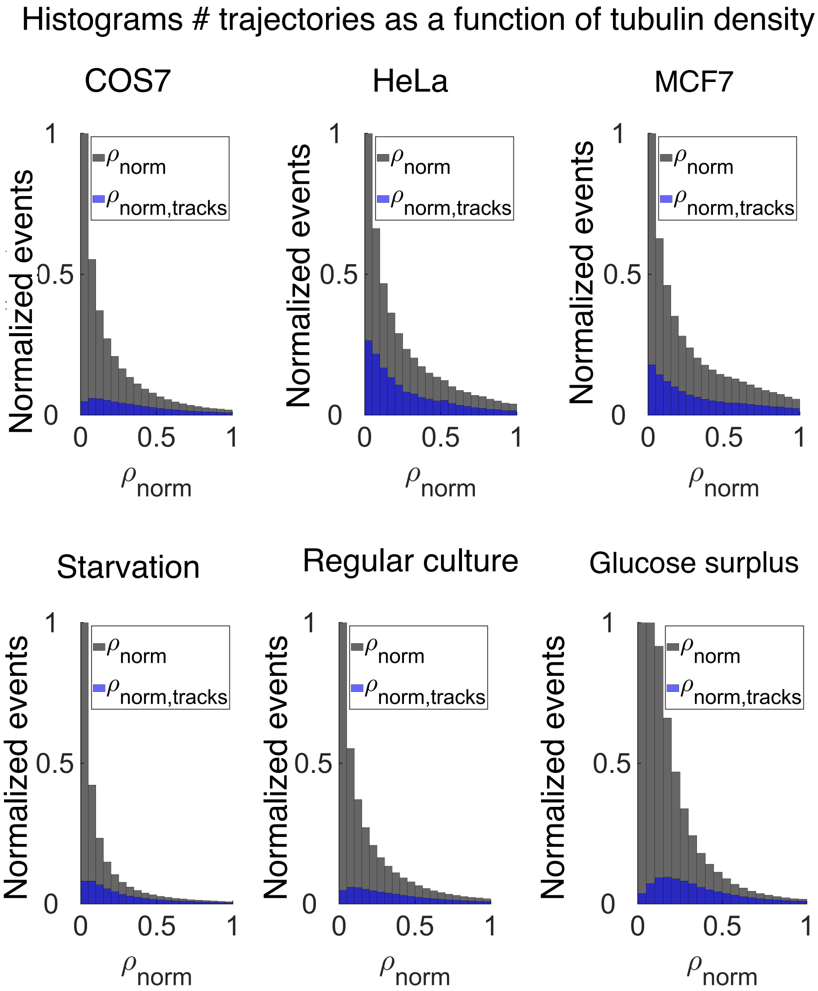


SI Figure 5: **Histograms showing the density distribution $\rho_{norm}$.** The density distribution $\rho_{norm}$ is analyzed within the whole cell (gray) in comparison to $\rho_{norm}$ only below detected trajectories (blue). The histogram is calculated from the normalized tubulin densities within the whole cell (gray) and for the density values below the detected trajectories (blue). From low to high $\rho_{norm}$, the number of events decays quickly from high to low values, respectively. Interestingly, in case of COS7 cells only very few high filament densities are detected, whereas in case of HeLa and MCF7 cells, the fraction of higher filament densities increases, and the number of events level off around $\sim 0.1$. A much stronger change is observed, when different cell culture conditions are compared. Here, the average filament number and density increase substantially from the case of cell starvation to regular culture to glucose surplus conditions. In all cases, the number of trajectories decays to zero with increasing $\rho_{norm}$, but the distribution experiences as substantial shift towards higher tubulin network densities. The tubulin density below trajectories (blue bar histogram) exhibits a similar trend, yet, on average, a shift to higher density values is observed. This shift indicates, that molecular motor trajectories are primarily found on or close to the tubulin filaments and less often in the large interspace between them.
